# Carbon Use Efficiency Predicts the Outcome of Microbial Community Coalescence

**DOI:** 10.64898/2026.12.21.775757

**Authors:** Jiayi Chen, Yan Zhu, Quqiming Duan, Samraat Pawar

## Abstract

The merger of distinct microbial communities—community coalescence—is ubiquitous in both natural and artificial systems, with profound consequences for ecosystem functioning. Yet, predicting or manipulating its outcome remains a major challenge. Using a general microbial consumer-resource model, we link a widely measured property of microbial communities, carbon use efficiency (CUE), to coalescence outcomes. We show that parental communities with higher CUE consistently dominate—in terms of species composition as well as relative abundances—following coalescence. This advantage stems from the fact that more efficient communities deplete resources to lower levels, making it harder for invasions to occur due to local niche saturation. The extent of this advantage depends on the resource environment established by residents and the resource-use traits of invaders. The functional consequences of coalescence are shaped by species-level CUEs, as the preferential survival and increased relative abundance of higher-CUE species raised overall community CUE.

Together, these findings identify the ecological conditions under which higher-CUE communities gain competitive advantages and indicate that CUE can predict community coalescence outcomes.

## 1 Introduction

Microbial community coalescence, the merging of previously distinct communities [Castledine et al., 2020a, Liu and Salles, 2024], is ubiquitous in natural and engineered systems, including during dietary ingestion [Jiang et al., 2025, Dutton et al., 2021], flood-driven habitat mixing [Li et al., 2024, Mansour et al., 2018], and artificial ecosystem selection [Swenson et al., 2000, Jiménez et al., 2017]. Indeed, practically all microbial communities across aquatic and terrestrial environments are, to varying degrees, products of repeated coalescence events.

Coalescence merges interaction networks [Rillig et al., 2015, Tikhonov, 2016, Lechón-Alonso et al., 2021], and the merged system can settle into divergent stable states — ranging from the absolute dominance of a single parent [Sierocinski et al., 2017] to the emergence of a “hybrid” community [Castledine et al., 2020b]. Which state is reached depends jointly on the complex interplay between competitive fitness of the parental communities and the altered environmental context [Tikhonov, 2016, Lechón-Alonso et al., 2021]. Thus, predicting the outcome of such events remains a challenge. A major advance was made by Tikhonov [2016], who demonstrated that a community’s competitive success depends on its aggregate capacity to deplete shared resources; its “collective fitness”, analogous to Tilman’s R* rule for populations (Tilman [1982]). Subsequently, Lechón-Alonso et al. [2021] showed that cross-feeding plays a pivotal role in a community’s emergent ability to dominate during coalescence, by making it more “cohesive” and thereby enhancing its resource-depletion capability. They further demonstrated that serial coalescence asymptotically increases this resource-depletion ability, making successive daughter communities increasingly resistant to invasion (more cohesive). More recently, Song et al. [2026] showed that such community-level competitive sorting is itself contingent on the strength of interspecies interactions: under weak interactions, species fates remain largely independent, whereas stronger interactions couple the fates of species within the same community and drive asymmetric dominance during coalescence. Thus, sufficiently strong interspecies interactions can cause communities to behave as cohesive units of selection.

However, resource depletion alone does not describe how consumed carbon is partitioned among biomass production, respiration and metabolite release [Widder et al., 2016, Stein et al., 2013]. Carbon use efficiency (CUE), defined as the fraction of consumed carbon that is converted into biomass growth rather than dissipated through respiration or leakage, is a measure of this allocation [Manzoni et al., 2012, Smith et al., 2021, Bradford and Crowther, 2013, Geyer et al., 2016, Sinsabaugh et al., 2013]. Under a common resource supply and loss regime, communities with higher CUE may support greater biomass production and thereby increase resource demand. When parental communities depend on shared limiting resources, this could allow higher-CUE communities to leave less favourable resource environments for invaders, linking carbon allocation to competitive outcomes [Mallon et al., 2015, Wei et al., 2015].

Community CUE is also a functional property of interest in its own right because of its relevance to ecosystem carbon retention [Feng et al., 2023, Kallenbach et al., 2016]. It integrates species-level efficiencies through their contributions to community carbon uptake, and can therefore change through shifts in species composition and abundance even when species traits remain fixed. Evaluating potential CUE under a common reference resource environment provides a basis for comparing communities and relating model predictions to growth-phase measurements of carbon allocation. This raises a complementary question: can coalescence enhance community CUE by changing which species persist and contribute most to carbon uptake?

Here, we use a microbial consumer–resource model incorporating cross-feeding to assemble communities with differing CUE and test whether parental CUE predicts compositional dominance after coalescence (Fig. 1). We then examine how resource depletion and reciprocal invasion asymmetry explain this relationship. Finally, we quantify changes in community CUE following coalescence and assess the contributions of species survival and shifts in carbon uptake among surviving species.

**Figure 1:**
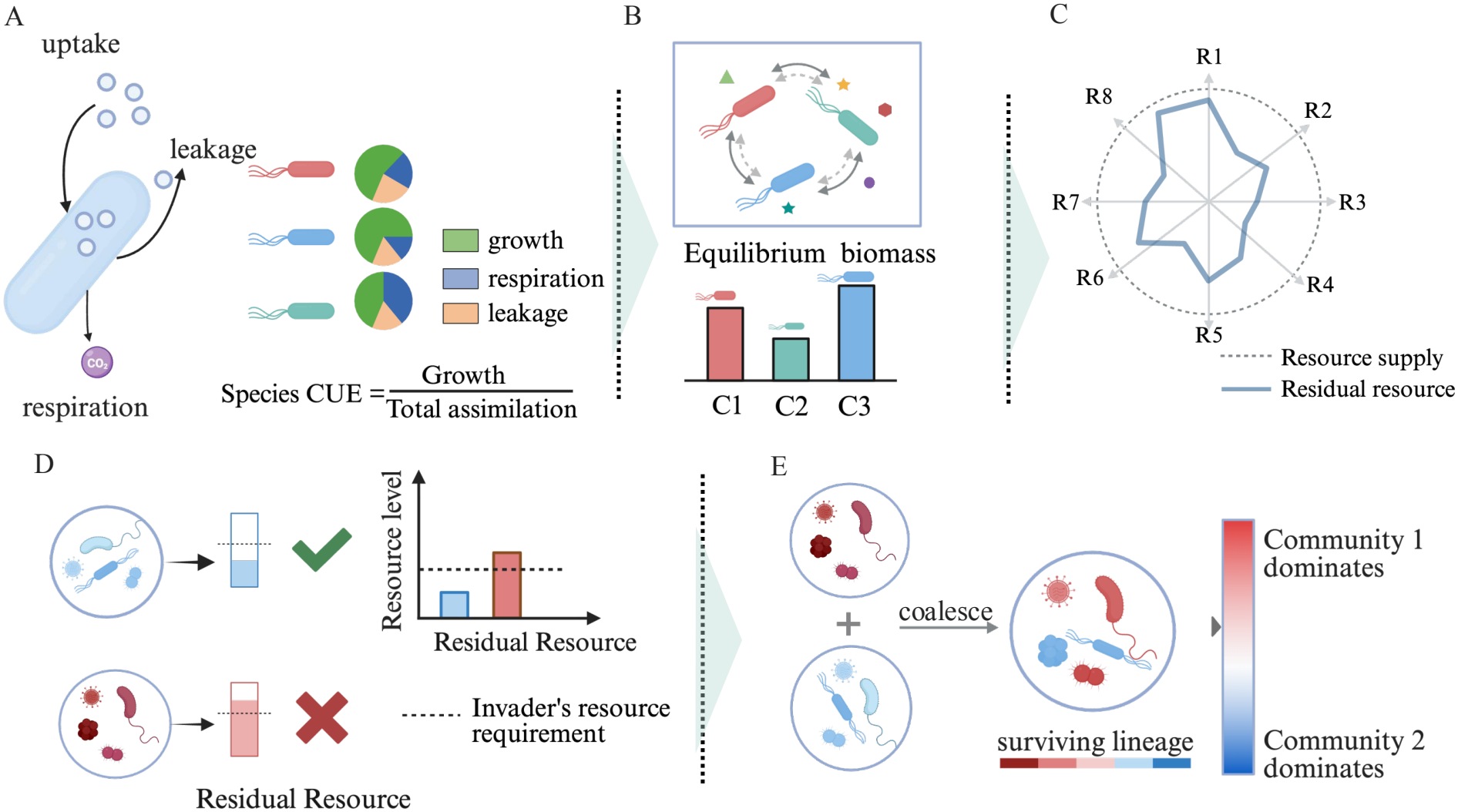
Theoretical framework. *(A-C)* Species metabolic traits and resource-mediated interactions shape equilibrium species abundances and resource concentrations during parental community assembly. Community CUE is calculated from the assembled species abundances and their efficiencies evaluated in a common reference resource environment. *(D)* An invader can establish when its limiting resource remains above the persistence threshold (dashed line). *(E)* Differences in resource depletion and invasion resilience shape community persistence and parental community dominance following coalescence.

## 2 Methods

Our modelling framework follows microbial communities from assembly to coalescence (Fig. 1). Species uptake, leakage, and maintenance traits determine their CUE in a common reference resource environment. During assembly, resource consumption and metabolite release shape species abundances and the resource environment generated by each community (Fig. 1A–C). We evaluate how these resource environments constrain invasion growth (Fig. 1D), then simulate the mixing of assembled communities to examine parental contributions to daughter community composition and changes in community CUE (Fig. 1E).

### 2.1 Mathematical model

We begin with the Microbial Consumer-Resource Model (MiCRM) [Marsland III et al., 2020], which tracks the biomass abundances of *N* microbial species, *C*_*i*_, and the concentrations of *M* resource types, *R*_*α*_:

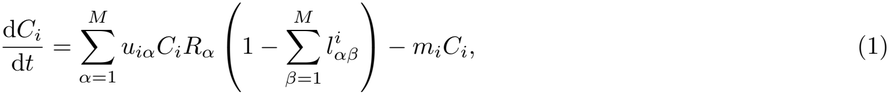

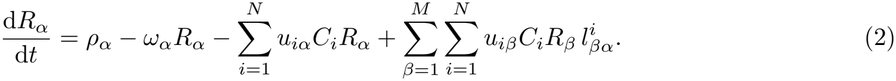

The *i*th species grows by consuming resources, with *u*_*iα*_ denoting the rate at which it consumes resource *α*. Of the consumed carbon, a fraction 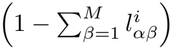 is assimilated into biomass, whereas the “leakage” coefficient 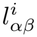 denotes the fraction of resource *α* that is converted into by-products *β* and released into the shared resource pool, thereby driving cross-feeding interactions. Each species also incurs a constant per-capita carbon loss *m*_*i*_ representing an aggregate biomass loss term.

The model assumes linear, non-saturating resource uptake, with species-specific uptake and leakage coefficients that remain fixed throughout community dynamics. Resources are expressed in common carbon-equivalent units. The resources are supplied at a constant rate *ρ*_*α*_ and diluted at a rate *ω*_*α*_, maintaining a chemostat-like environment. Later, we show that our results do not depend on this specific resource supply regime or rates (Supplementary S5).

### 2.2 Carbon use efficiency (CUE)

We define species-level CUE, *ε*_*i*_, as net biomass production per unit carbon uptake under a defined resource environment:

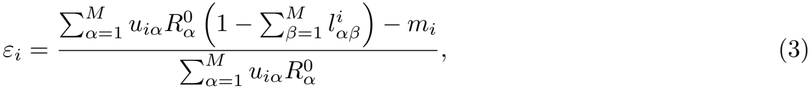

Here, **R**^0^ is the vector of the defined resource environment at an initial low concentration (where species are growing exponentially). Next, we define community CUE as:

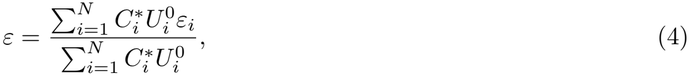

where 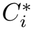 is the equilibrium biomass of species *i* and 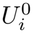 the total uptake rate of species *i* at a particular (reference) low-resource environment 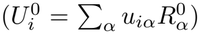. Community CUE is the ratio of total community biomass production to total carbon uptake, consistent with the empirical production-to-uptake definition of CUE [Geyer et al., 2016]. The relationship of Eq. 3 to empirical CUE measures is explained further in Supplementary Section S4 [Sinsabaugh et al., 2013, Cakin et al., 2026] (also see Discussion).

### 2.3 Residual resource avaibility

A community-level generalisation of the *R*^∗^ principle [Tilman, 1982] is that communities that deplete limiting resources to lower equilibrium levels create more restrictive conditions for potential invaders [Tikhonov, 2016, Lechón-Alonso et al., 2021]. We therefore quantify the residual resource environment generated by each assembled community using total residual resource concentration:

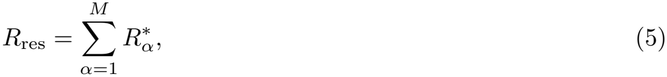

where 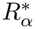 denotes the equilibrium abundance of resource *α*.

### 2.4 Dominance and compositional similarity

We used Bray–Curtis similarity to quantify dominance in terms of both species composition and relative abundances after coalescence:

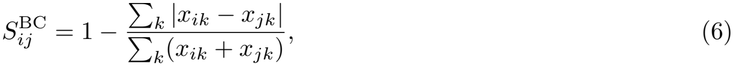

where *x*_*ik*_ denotes the relative abundance of species *k* in community *i*. This metric ranges from 0 (completely dissimilar) to 1 (identical composition). Then, dominance is defined as:

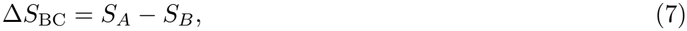

where *S*_*A*_ and *S*_*B*_ denote the daughter’s Bray-Curtis similarity to parents *A* and *B*, respectively. This measure ranges from *−*1 (greater resemblance to parent *B*) to +1 (greater resemblance to parent *A*).

### 2.5 Coalescence simulations

We implemented two coalescence scenarios: symmetric and asymmetric. For each, we first generated a regional species pool (*N* = 1000) and resource pool (*M* = 100) by randomly sampling uptake and leakage matrices from Dirichlet distributions, constraining total uptake to 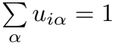 and total leakage to 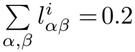 for each species. This ensured controlled variation in metabolic strategies while maintaining comparable total investment across species.

From this pool, we randomly sampled two non-overlapping subsets of *N* = 100 species. Both parental communities were assembled on the same set of *M* = 50 resource types. For all simulations, the resource supply rate was set to *ρ*_*α*_ = 0.6, the resource dilution rate to *ω*_*α*_ = 0.1, and the initial resource concentrations to 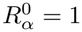 for all *α*, and the initial species abundances to *C*_*i*_(0) = 0.01 for all *i*. All species shared identical maintenance costs unless otherwise specified.

For the baseline coalescence scenario, parental communities were first simulated independently to equilibrium, defined by |*dC*_*i*_*/dt*| *<* 10^−5^ for all species *i*. The equilibrium biomass vectors of both communities were then combined and introduced into a shared environment, with resource concentrations initialised to the baseline values 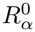. The merged community was subsequently simulated to equilibrium using the same convergence and extinction criteria. This scenario represents the symmetric mixing of two independently assembled stable communities and serves as the primary test of whether community-level CUE differences predict dominance under identical environmental conditions.

## 3 Results

### 3.1 Community CUE predicts dominance after coalescence

Across 600 simulated coalescence events, daughter communities generally resembled the higher-CUE parent in species composition (Fig. 2). Compositional dominance, measured by the Bray-Curtis similarity difference (Eq. 6), increased with the parental CUE difference, Δ*ε* = *ε*_*A*_ *− ε*_*B*_: the metric approaches *−*1 when parent B has a substantial CUE advantage, and +1 when parent A has such an advantage. If the CUE values of the parents are similar, the outcomes of coalescence vary widely, with either parent potentially becoming dominant. Conversely, larger absolute CUE differences were accompanied by a more consistent compositional advantage for the higher-CUE parent.

**Figure 2:**
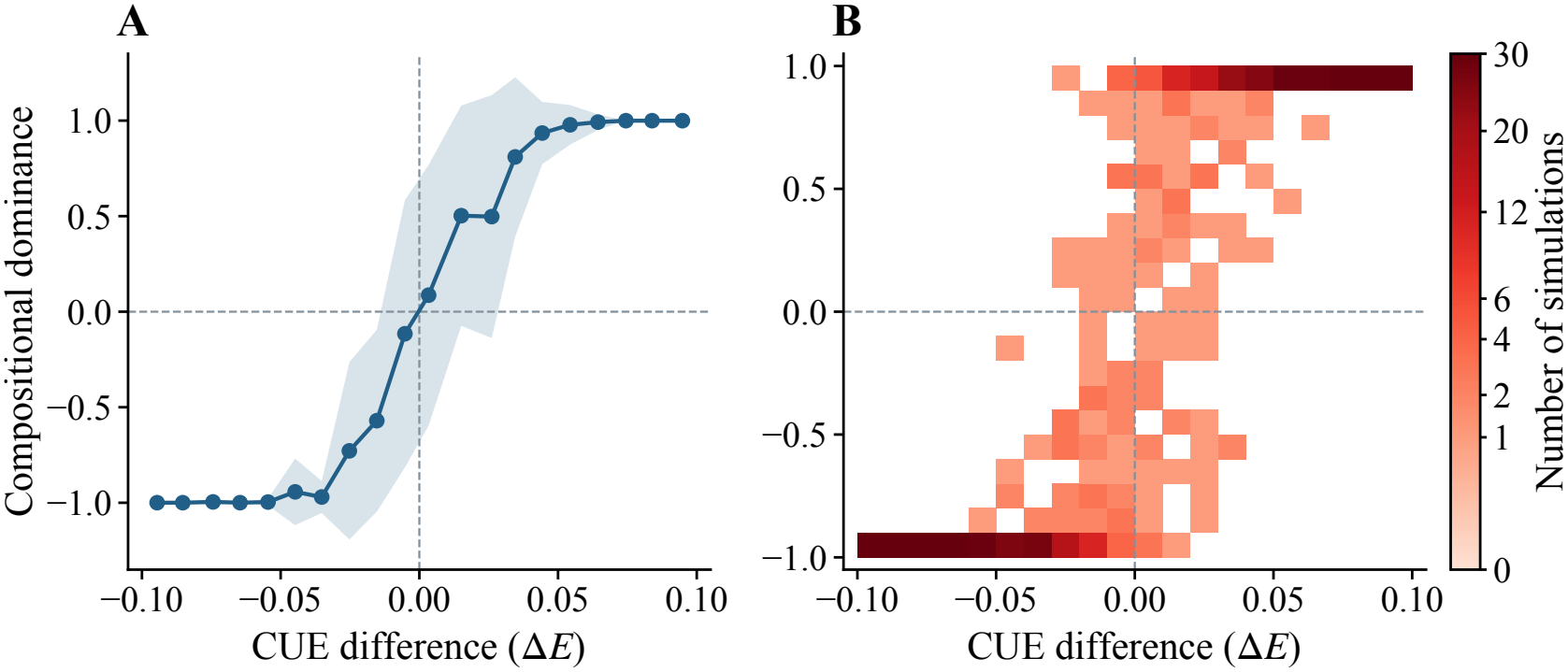
Parental community CUE advantage predicts dominance during coalescence. **A** Coalescence outcomes averaged within bins of parental CUE difference. Compositional dominance increases with the difference in carbon use efficiency (Δ*ε*_comm_). As ΔCUE (calculated as CUE_1_ *−* CUE_2_) crosses zero, a corresponding switch occurs in the dominance between the post-coalescence community and its parents, indicating a transition in community composition. **B** Heatmap of the distribution of 600 simulated coalescence outcomes. Colour indicates the number of simulations per bin. Outcomes concentrate at the extremes of compositional dominance, showing that one parent typically dominates the daughter community, especially when parental CUE differs strongly.

### 3.2 Resource depletion explains dominance

We now explain why parental CUE difference predicts coalescence outcome. For this, we need to consider the growth of a rare species in an equilibrium environment generated by parental communities. This is because a species’ ability to invade a particular resource environment at equilibrium is expected to predict its ability to successfully establish when two communities are mixed in the same “native” environment (Diaz-Colunga et al. [2022]).

Define effective resource-use coefficients as

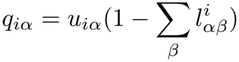

and the resource depletion vector as

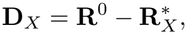

where **R**^0^ is the initial resource abundance vector while 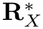 refers to the equilibrium resource abundance of community *X*.

The initial net growth rate of a rare species *i* in the resource environment established by community *X* is then

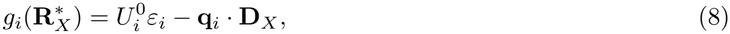

where **q**_*i*_ is the vector of all the *q*_*iα*_’s of the *i*th species. Positive initial growth requires that growth potential 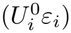 exceeds the growth reduction imposed by resident resource depletion.

At parental equilibrium, surviving residents satisfy 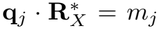 Combining this condition with the definition of community CUE gives

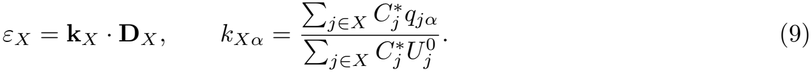

Community CUE therefore reflects a weighted sum of resource depletion, with weights determined by resident composition and effective resource use. In the simulations, higher-CUE communities generally left fewer total residual resources (Fig. 3A). The effect of this depletion on a potential invader depends on which resources were depleted and how strongly the invader uses them, as expressed by **q**_*i*_ · **D**_*X*_ in Eq. (8).

**Figure 3:**
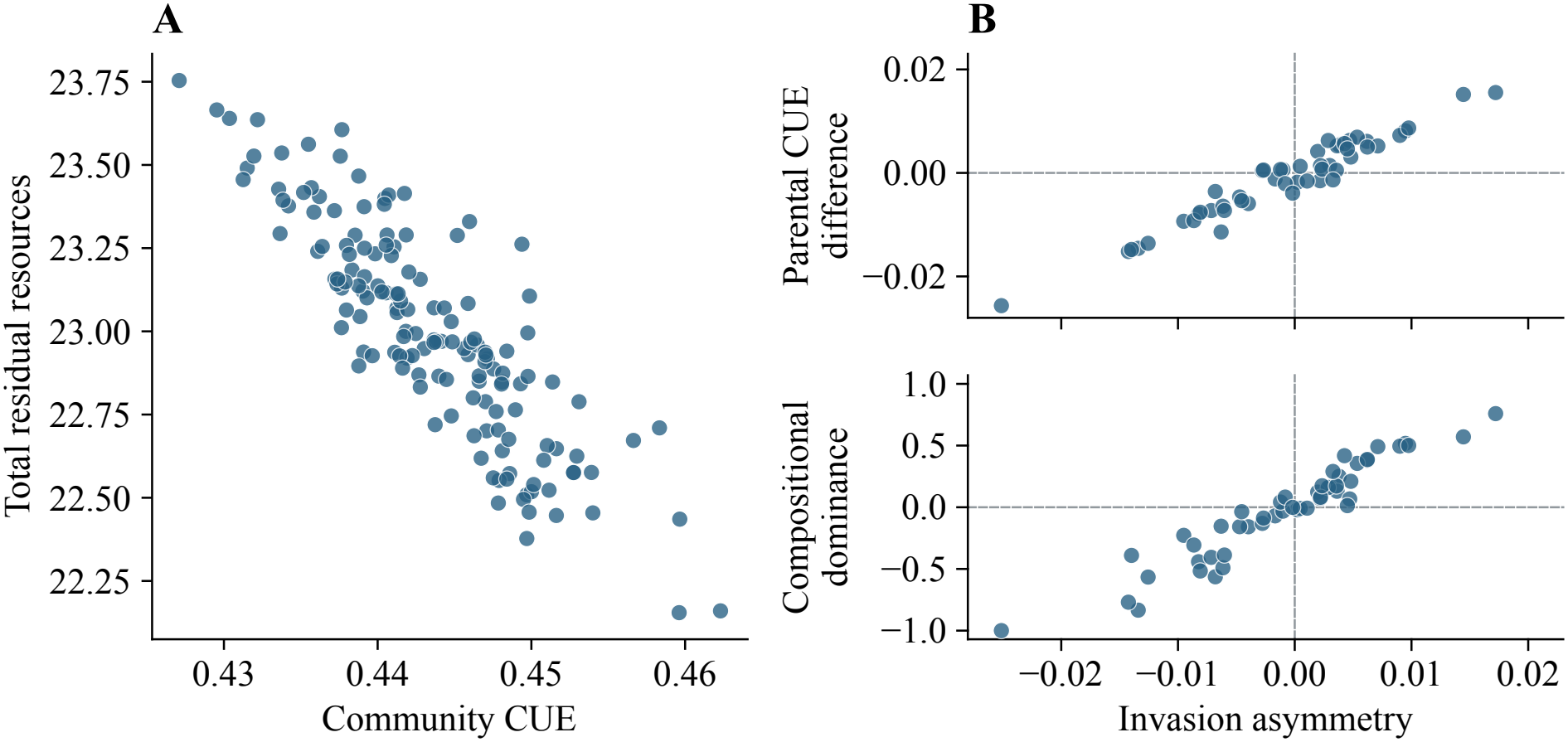
Resource depletion and invasion asymmetry link parental community CUE to compositional dominance. **(A)** Total equilibrium residual resource concentration, 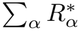, decreases with community CUE, from 50 coalescence simulations. **(B)** Relationships between reciprocal invasion asymmetry and parental CUE difference (upper panel) and compositional dominance (lower panel). Positive invasion asymmetry indicates a relative invasion advantage for parent A, and positive compositional dominance indicates greater Bray–Curtis similarity between the daughter community and parent A.

Let 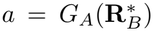 and 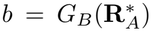 denote initial community growth rates in the opposite parent’s resource environment, weighted by their respective parental biomass proportions. With *U*_*X*_ and **q**_*X*_ denoting biomass-weighted mean reference uptake and effective resource use, parental equilibrium gives

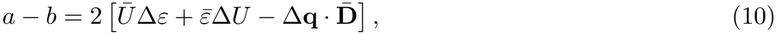

where overbars denote arithmetic means across parents and differences are taken as *A − B*. The first term captures the contribution of CUE differences at mean uptake; the remaining terms account for differences in uptake capacity and resource use. This decomposition links invasion asymmetry to the balance between reference growth potential and sensitivity to resource depletion. A CUE advantage contributes positively to invasion asymmetry, but differences in uptake and effective resource use can reinforce or offset that contribution.

When parental CUE values are similar, the contribution of *Ū* Δ*ε* is small, allowing differences in uptake and resource use to determine the direction of invasion asymmetry. Conversely, as the absolute difference in parental CUE increases, *Ū* Δ*ε* can outweigh these other contributions, favouring invasion by species from the higher-CUE parent (Figure 2B).

Simulation results further indicate that the asymmetry in mutual invasion typically increased with parental CUE difference. Fig. 3B indicates that the higher-CUE community typically had a relative initial growth advantage. This advantage was in turn positively associated with dominance after coalescence. Together, these results suggest that differences in resource depletion mediate the relationship between parental CUE and dominance through their effects on reciprocal invasion growth.

### 3.3 Species sorting increases community CUE after coalescence

Having established that parental CUE predicts the compositional outcome of coalescence, we next examined how functional consequences are shaped. Specifically, we asked whether coalescence systematically increases community CUE and which ecological processes underlie this change.

As shown in Fig. 4A, coalescence significantly increased CUE relative to that of the parents. To identify the mechanism behind this result, we begin with our definition of community CUE (Eq. 4) and express community CUE as a weighted average of species-level CUE:

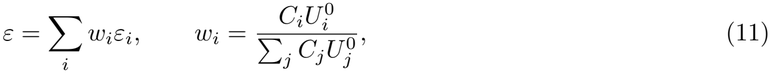

where *w*_*i*_ represents the fraction of total community carbon uptake contributed by species *i*. Because species abundances determine their relative contributions to community carbon uptake, we first examined whether species-level CUE was associated with equilibrium abundance. Across both parental and daughter communities, the equilibrium abundances of surviving species increased asymptotically with species-level CUE (Fig. S2), suggesting that higher-CUE species tend to contribute disproportionately to community carbon uptake.

**Figure 4:**
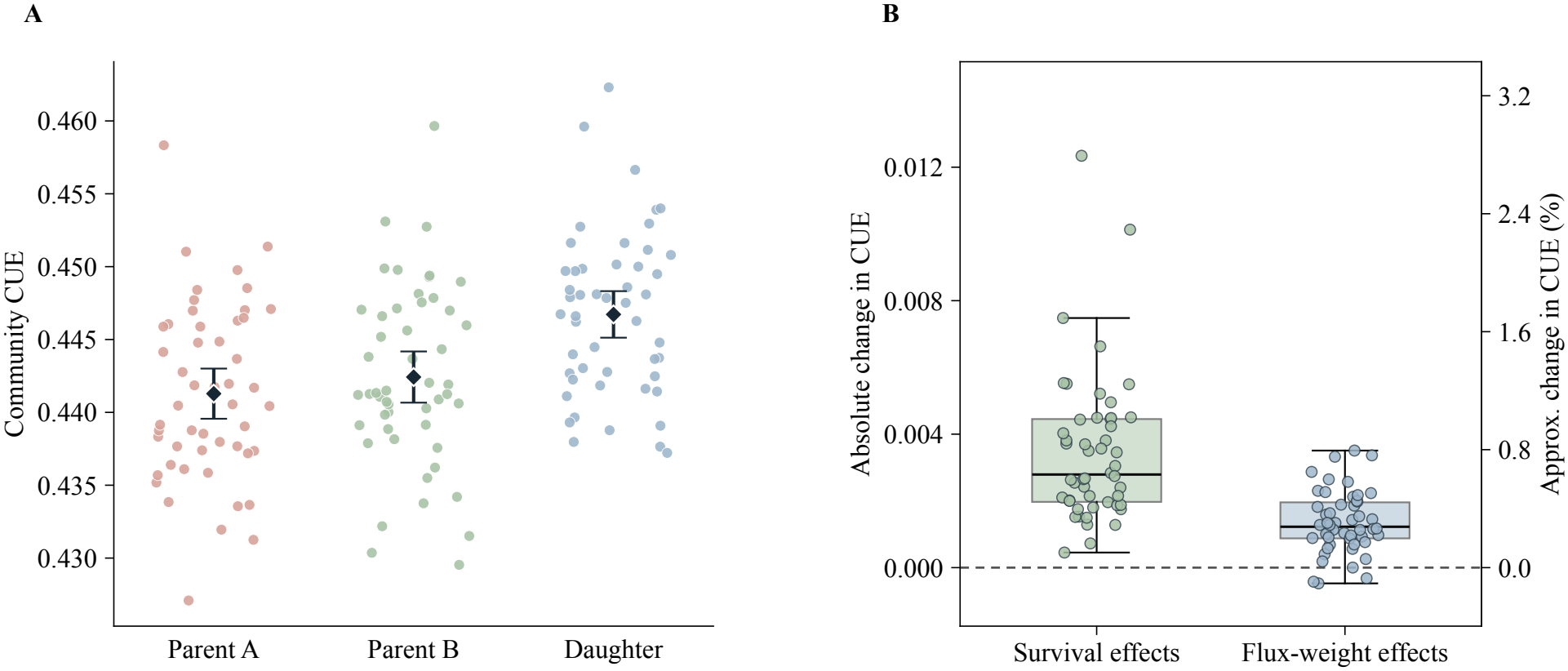
Survival filtering and flux-weight redistribution contribute to increased community CUE after coalescence. **(A)** Distributions of reference-uptake-flux-weighted community CUE, *ε*, for the two parental community sets and the corresponding coalesced communities (*n* = 50 coalescence events). Coloured points represent individual communities, while black diamonds and error bars indicate means and 95% confidence intervals, respectively. **(B)** Partitioning the CUE shift from the initial mixture (*ε*_mix_) to the coalesced community (*ε*_final_) into survival filtering (*ε*_survivors_ *− ε*_mix_) and flux-weight redistribution (*ε*_final_ *− ε*_survivors_).

Given that species-level CUE and reference uptake rates remain fixed during coalescence, changes in community CUE arise entirely from changes in species abundances, which could occur through two processes: the loss of species during coalescence and changes in the relative abundances of surviving species.

To quantify the contributions of these two processes, we compared the final community with the initial parental mixture. To isolate the contribution of species loss, we calculated the CUE of a hypothetical community containing only the final surviving species, while retaining their initial relative abundances:

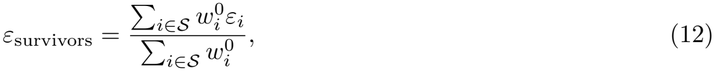

where *S* denotes the set of species surviving at equilibrium.

Defining the CUE of the initial parental mixture as

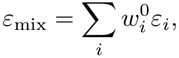

and that of the daughter community at equilibrium as

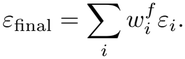

Here, 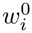 and 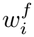 denote the uptake weights at mixing and at equilibrium, respectively.

We can then decompose the total change in community CUE as

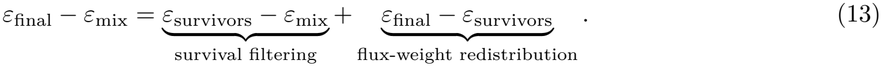

Both components contributed positively to the increase in community CUE (Fig. 4B). Species filtering accounted for most of the increase in community CUE, reflecting the preferential retention of higher-CUE species. Changes in the relative abundances of surviving species made a smaller but positive contribution by further shifting carbon uptake towards higher-CUE species. Consistent with these findings, surviving species tended to have higher CUE, and their equilibrium abundances increased asymptotically with species-level CUE across both parental and daughter communities (Fig. S2).

## 4 Discussion

Community coalescence brings together previously assembled communities, raising the question of whether properties measured at the community level can predict their contributions to the resulting community [Rillig et al., 2015, Tikhonov, 2016]. Previous theoretical studies have established two key insights: community-level resource depletion determines competitive success [Tikhonov, 2016]; and cooperative cross-feeding can enhance coalescence outcomes by increasing effective resource use [Lechón-Alonso et al., 2021]. These findings show that both interaction-driven changes in the resource environment and species-sorting and flux-redistribution-driven changes in interaction structure contribute to coalescence outcomes. Yet it remains unclear how well community CUE, which integrates species-level metabolic traits and their uptake contributions, predicts coalescence outcomes and how coalescence itself changes community functioning.

We address these questions using a flux-based definition of community CUE that integrates species-level efficiencies according to their biomass and uptake contributions in a common reference resource environment. Our results show that communities with higher CUE contribute more to the composition of daughter communities. Equilibrium growth conditions link community CUE to resource depletion and reciprocal invasion growth, providing a mechanistic explanation for this pattern. Coalescence also increased community CUE, primarily through species sorting, in which higher-CUE species were preferentially retained. Among surviving species, changes in relative abundance further increased community CUE by shifting a greater proportion of total carbon uptake towards more efficient species.

Tikhonov [2016] demonstrated that community-level resource depletion can predict coalescence success even when intrinsic species performance is a poor predictor of survival. Our results connect this community-level perspective to species metabolic traits through a flux-weighted definition of CUE. At parental equilibrium, community CUE measures resource depletion weighted by resident resource use, providing a metabolic interpretation of the resource environments that mediate competition. Furthermore, Lechón-Alonso et al. [2021] showed that cooperation can enhance the dominance of coalescence. Across both parental and daughter communities, community CUE was positively associated with leakage-mediated facilitation and negatively associated with depletion-mediated competition (Fig. S1). By altering resource availability, cross-feeding and competition may influence which species persist and their relative contributions to community carbon uptake. These associations suggest that resource-mediated interactions may contribute to variation in community CUE and thereby influence the outcomes of coalescence.

Our findings also connect to the resource-depletion principle underlying classical *R*^∗^ theory [Tilman, 1982]. In a single-resource setting, a resident can prevent a competitor from invading by maintaining resource concentrations below the competitor’s zero-net-growth threshold. In our model, parental communities similarly modify resource availability and thereby constrain invasion growth. With multiple resources, however, lower total residual resource concentrations do not necessarily imply a less favourable environment for every invader: the effect of depletion depends on the invader’s effective uptake rates for each resource. Because community CUE reflects depletion weighted by resident resource use, its ability to predict invasion advantage depends partly on the alignment between resident and invader resource requirements.

Importantly, our results demonstrate that preferential survival of higher-CUE taxa persists despite substantial initial abundance disadvantages (Figure S3). Species persistence after coalescence is governed primarily by whether the retained carbon fraction exceeds the invasion threshold imposed by the resident environment. This provides a mechanistic rationale for observations that coalescence outcomes often reflect structured ecological filtering rather than simple additive mixing [Castledine et al., 2020a].

Several limitations define the scope of these conclusions.

Community CUE should not be interpreted as a universal measure of community competitive ability: its predictive value is conditional on the target environment and on whether resident depletion affects resources required by the introduced community. Empirical application will therefore require CUE measurements to be paired with information about resource use and the environmental context of coalescence.

Also, the MiCRM abstracts microbial physiology to uptake, leakage, and maintenance parameters and does not incorporate regulatory plasticity or spatial heterogeneity. Moreover, our CUE measure is evaluated under a fixed reference resource environment, whereas realised CUE can vary with temperature and stoichiometric constraints [Pold et al., 2020]. Extending this framework to environmentally responsive CUE will clarify how invasion ordering shifts under fluctuating climates and nutrient regimes. Further theoretical work is needed to establish how resource supply regimes influence the predictive value of community CUE. Empirical tests would help determine whether the proposed mechanism generalises across microbial communities.

Nevertheless, our results lay the foundation for a novel, practical framework for predicting and guiding community-based microbial interventions. Our theoretical CUE measure is directly related to empirical measurements (Supplementary Section S4; Fig S4), providing a basis for experimental validation of our theoretical predictions using current and emerging techniques [Cakin et al., 2026]. In applications such as microbiome transplantation and synthetic community assembly, donor communities could be screened for CUE under resource conditions representative of the receiving environment. When donor and resident communities depend on shared limiting resources, a higher-CUE donor is expected to generate stronger resource depletion and make a larger contribution to the resulting assemblage. Modifying resource supply to alter shared resources could offer another way to regulate community replacement, which remains to be tested experimentally. The increase in daughter-community CUE also motivates testing whether parental communities can be selected to enhance function.

## 5 Code Availability

All simulation code and analysis scripts used are available at https://github.com/EcoEngLab/CUE_predict_coalescence.git.

