## Supplementary Information for "Carbon Use Efficiency Predicts the Outcome of Microbial Community Coalescence"

### Supplementary Material

### S1 Parameterization

Baseline settings and initial conditions are summarised in Table S1. For each baseline replicate, we generated

Table S1: Baseline parameters and initial conditions

| Quantity | Baseline value | Units | Interpretation |
| --- | --- | --- | --- |
| Regional species pool | $N_{\text{pool}} = 1000$ | Count | Available species |
| Regional resource pool | $M_{\text{pool}} = 100$ | Count | Available resource types |
| Initial parental richness | $N_A = N_B = 100$ | Count | Species per inoculum |
| Local resource richness | $M = 50$ | Count | Shared resource types |
| Reference resources | $R_\alpha^0 = 1$ | mg C $L^{-1}$ | Initial and reference resource concentration |
| Initial species biomass | $C_i(0) = 0.01$ | mg C $L^{-1}$ | Equal assembly inocula |
| Resource supply | $\rho_\alpha = 0.6$ | mg C $L^{-1}$ $h^{-1}$ | Continuous input |
| Resource loss | $\omega_\alpha = 0.1$ | $h^{-1}$ | First-order removal |
| Biomass loss | $m_i = 0.2$ | $h^{-1}$ | Per-capita loss |
| Survival cutoff | $C_{\text{cut}} = 10^{-5}$ | mg C $L^{-1}$ | Survivor classification |
| Asymmetric inoculation | 10% or 1% | Dimensionless | Parental biomass retained |

a regional pool of 1,000 species and 100 resource types. We then sampled two disjoint sets of 100 species and a common set of 50 resources without further normalisation, allowing total local uptake capacity to vary among species. For each species, raw leakage entries were also drawn independently from a Dirichlet distribution. Leakage was normalised across output resources for each consumed resource and renormalised after selecting the local resource set, ensuring $\sum_\beta l_{\alpha\beta}^i = 0.2$ for every species and consumed resource. No modular preference was imposed in the baseline simulations. Biomass-loss rates were identical across species, $m_i = 0.2 \text{ h}^{-1}$.

All parental communities were initialized with resource concentrations ($R_\alpha^0 = 1 \text{ mg}, \text{C}, \text{L}^{-1}$) and species biomasses ($C_i(0) = 0.01 \text{ mg}, \text{C}, \text{L}^{-1}$). The same resource environment was used to evaluate potential CUE, providing a common basis for comparing species and communities. For baseline coalescence, we combined the assembled parental biomass vectors without equalising their total biomasses, and reset resources to ($\mathbf{R}^0$).

The coupled consumer–resource equations were integrated using the backward differentiation formula method. In the current baseline implementation, integration proceeded until the absolute per-capita growth rates of all surviving species are below ($10^{-5} \text{ h}^{-1}$), or the maximum integration time of ($2 \times 10^6 \text{ h}$) was reached. Survivors were defined separately by an endpoint biomass exceeding ($10^{-5} \text{ mg C L}^{-1}$). The baseline analyses comprised 50 parental pairs, and each asymmetric inoculation treatment included ten pairs. These analyses were treated as separate simulation cohorts.

### S2 Mechanistic derivation and validation of the CUE–Dominance relationship

Here, we present the full derivation linking parental CUE differences to dominance after coalescence. Define $q_{i\alpha} = u_{i\alpha}(1 - \sum_\beta l_{\alpha\beta}^i)$, retained uptake then is $A_i(\mathbf{R}) = \mathbf{q}_i \cdot \mathbf{R}$, and reference uptake $U_i^0 = \sum_\alpha u_{i\alpha} R_\alpha^0$. The species CUE definition implies $U_i^0 \varepsilon_i = A_i(\mathbf{R}^0) - m_i$. Consequently, the initial net growth rate of species $i$ in the equilibrium environment of resident community $X$ is

$$g_i(\mathbf{R}_X^*) = U_i^0 \varepsilon_i - \mathbf{q}_i \cdot \mathbf{D}_X, \qquad \mathbf{D}_X = \mathbf{R}^0 - \mathbf{R}_X^*. \tag{A1}$$

Positive initial growth requires reference growth potential to exceed the effect of resident resource depletion. For surviving residents, $\mathbf{q}_j \cdot \mathbf{R}_X^* = m_j$, and hence $U_j^0 \varepsilon_j = \mathbf{q}_j \cdot \mathbf{D}_X$. Substitution into the flux-weighted community CUE gives

$$\varepsilon_X = \mathbf{k}_X \cdot \mathbf{D}_X, \qquad k_{X\alpha} = \frac{\sum_{j \in X} C_j^* q_{j\alpha}}{\sum_{j \in X} C_j^* U_j^0}. \tag{A2}$$

Thus, community CUE measures resource depletion weighted by resident resource use.

This weighted depletion is related to total residual resources. For a common reference concentration $R^0_\alpha = R_{\text{ref}}$, define $\bar{k}_X = M^{-1} \sum_\alpha k_{X\alpha} > 0$ and $R^*_{\text{tot},X} = \sum_\alpha R^*_{X\alpha}$. Using

$$\sum_\alpha k_{X\alpha} R^*_{X\alpha} = \bar{k}_X R^*_{\text{tot},X} + M \operatorname{Cov}_\alpha(k_{X\alpha}, R^*_{X\alpha}) \tag{A3}$$

gives

$$R^*_{\text{tot},X} = M R_{\text{ref}} - \frac{\varepsilon_X}{\bar{k}_X} - \frac{M \operatorname{Cov}_\alpha(k_{X\alpha}, R^*_{X\alpha})}{\bar{k}_X}. \tag{A4}$$

Variation in resource-use weights and their covariance with residual resources can modify the association between CUE and total residual resources.

The effect on an invader depends on whether resident depletion affects the resources that it uses.

For $\mathbf{k}_X \neq \mathbf{0}$, write

$$\mathbf{q}_i = c_{iX} \mathbf{k}_X + \boldsymbol{\delta}_{iX}, \qquad c_{iX} = \frac{\mathbf{q}_i \cdot \mathbf{k}_X}{\mathbf{k}_X \cdot \mathbf{k}_X}, \qquad \boldsymbol{\delta}_{iX} \cdot \mathbf{k}_X = 0. \tag{A5}$$

Equations (A1) and (A2) then imply

$$g_i(\mathbf{R}^*_X) = U^0_i \varepsilon_i - c_{iX} \varepsilon_X - \boldsymbol{\delta}_{iX} \cdot \mathbf{D}_X. \tag{A6}$$

For a given invader, higher resident CUE reduces invasion growth when $c_{iX} > 0$ and the alignment coefficient and mismatch term vary little among residents.

To compare parental lineages, let $p_{iX}$ denote parental relative biomass and define

$$U_X = \sum_{i \in X} p_{iX} U^0_i, \qquad \mathbf{q}_X = \sum_{i \in X} p_{iX} \mathbf{q}_i, \qquad \bar{m}_X = \sum_{i \in X} p_{iX} m_i. \tag{A7}$$

Growth averaged over these fixed parental proportions satisfies

$$G_X(\mathbf{R}) = \mathbf{q}_X \cdot \mathbf{R} - \bar{m}_X = U_X \varepsilon_X - \mathbf{q}_X \cdot (\mathbf{R}^0 - \mathbf{R}). \tag{A8}$$

Define reciprocal invasion rates $a = G_A(\mathbf{R}^*_B)$ and $b = G_B(\mathbf{R}^*_A)$.

At parental equilibrium, $U_X \varepsilon_X = \mathbf{q}_X \cdot \mathbf{D}_X$. Writing $\delta\mathbf{R} = \mathbf{R}^*_B - \mathbf{R}^*_A$ gives $a = \mathbf{q}_A \cdot \delta\mathbf{R}$ and $b = -\mathbf{q}_B \cdot \delta\mathbf{R}$.

With overbars denoting arithmetic means and differences taken as $A - B$, subtraction of the parental equilibrium identities yields

$$\bar{U} \Delta\varepsilon + \bar{\varepsilon} \Delta U = U_A \varepsilon_A - U_B \varepsilon_B = \Delta\mathbf{q} \cdot \bar{\mathbf{D}} + \frac{a - b}{2}. \tag{A9}$$

Therefore,

$$a - b = 2 \left[ \bar{U} \Delta\varepsilon + \bar{\varepsilon} \Delta U - \Delta\mathbf{q} \cdot \bar{\mathbf{D}} \right]. \tag{A10}$$

This exact decomposition separates the contribution of parental CUE difference from uptake and resource-use differences, which can reinforce or offset the CUE advantage.

### S3 Community CUE and resource-mediated interactions

Previous modelling work has linked coalescence success to the balance between resource competition and facilitation within parental communities ([Lechón-Alonso et al., 2021]. To include this in our framework, we quantified the potential for leakage-mediated facilitation and depletion-mediated competition in parental and daughter communities.

Define community-level facilitation $F$ as the degree of alignment between metabolic leakage and community-level resource demand:

$$L^{\text{eff}}_{i,\alpha} = \left( \sum_{\beta \neq \alpha} l_{i\beta\alpha} \right) \left( \frac{1}{N - 1} \sum_{j \neq i} u_{j\alpha} \right),$$

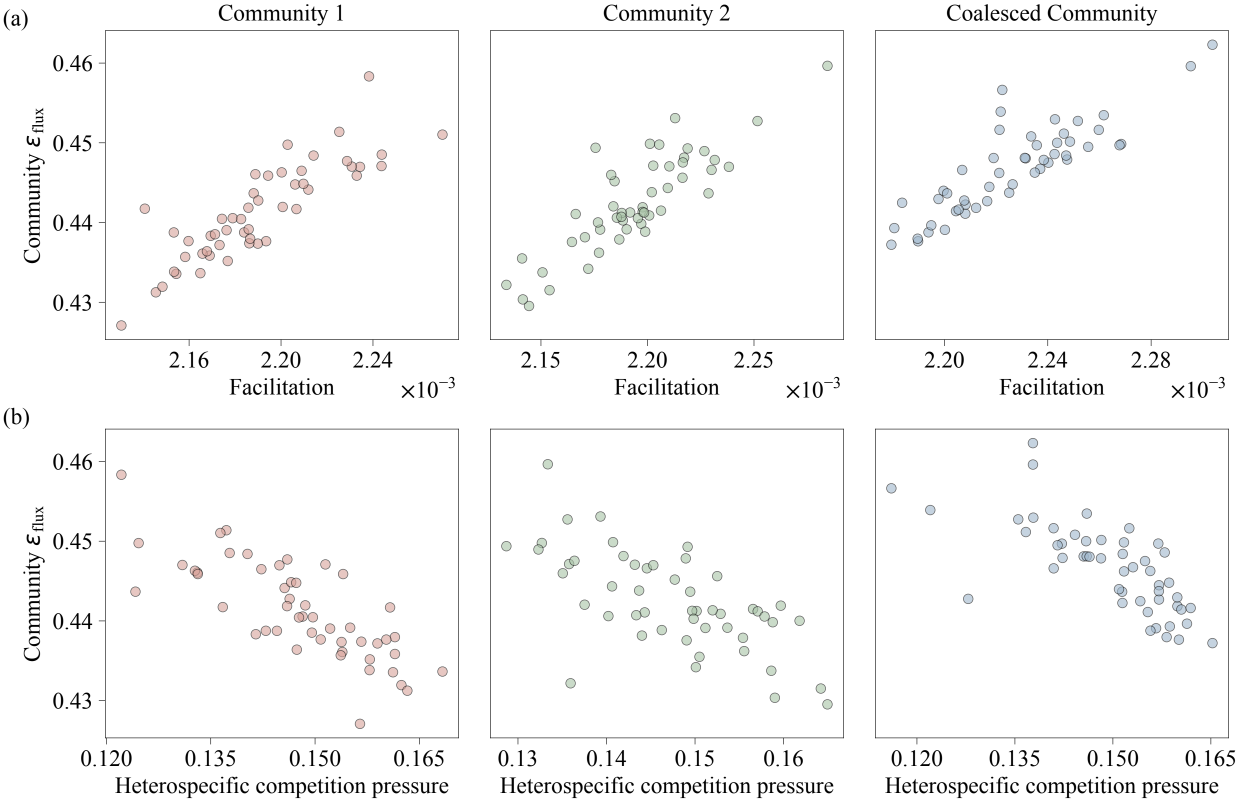


Figure S1: **Community-level CUE is associated positively with facilitation and negatively with depletion-mediated competition.** **(a)** Community-level CUE is positively associated with facilitation across parental and coalesced communities, with coalesced communities exhibiting slightly higher facilitation than their parental communities. **(b)** In contrast, community-level CUE decreases with competition. Coalesced communities exhibited higher overall competitive pressure than either parental community.

This measure combines the effect of both metabolic supply (leakage) and consumer demand (uptake): the first term captures the total metabolic byproduct $\alpha$ leaked by species $i$, and the second term the average capacity of the rest of the community to consume that specific metabolite. Community-level facilitation is then:

$$F = \frac{1}{N} \sum_{i=1}^{N} \sum_{\alpha=1}^{M} L_{i,\alpha}^{\text{eff}}. \tag{A11}$$

Higher values of $F$ indicate a stronger structural potential for cross-feeding interactions.

We quantify community-level competition by using the reduction in species growth associated with resource consumption by other community members. The effective growth of the $i$th species response to resource $\alpha$ is

$$q_{i\alpha} = u_{i\alpha}(1 - \sum_{\beta} l_{\alpha\beta}^{i}), \tag{A12}$$

At the community equilibrium, we defined the pairwise depletion-mediated competition coefficient as

$$A_{ij}^{\text{dep}} = \sum_{\alpha} q_{i\alpha} u_{j\alpha} \frac{R_{\alpha}^{*}}{\omega_{\alpha} + \sum_{s} u_{s\alpha} C_{s}^{*}}, \tag{A13}$$

which combines the dependence of species $i$ on each resource, the depletion imposed by species $j$, and how strongly equilibrium resource concentrations respond to changes in resource consumption.

Community-level depletion-mediated competition is then

$$\mathcal{C}_{\text{dep}} = \frac{\displaystyle\sum_{i=1}^{S} C_{i}^{*} \left( \sum_{j=1 \; j \neq i}^{S} A_{ij}^{\text{dep}} C_{j}^{*} \right)}{\displaystyle\sum_{i=1}^{S} C_{i}^{*}}, \tag{A14}$$

where $S$ is the number of surviving species in the community. For each focal species, we summed the depletion-mediated effects of all other species, weighted by their equilibrium biomasses. We then averaged these total effects across focal species, using their equilibrium biomass weights. Higher values indicate greater competitive pressure within the community.

Within both parental groups and daughter communities, CUE was positively associated with facilitation potential and negatively associated with depletion-mediated competitive pressure (Fig S1. Higher-CUE communities therefore exhibited interaction structures characterised by greater potential for resource exchange and lower competitive pressure within each group, which also complement the filtering–reweighting decomposition.

### S4 Threshold-saturation structure of equilibrium abundance

Community CUE depends on species persistence and relative contributions to carbon uptake. Relating species CUE to equilibrium abundance therefore helps interpret the survival filtering and uptake-flux redistribution described in the main text. Here we derive the invasion threshold and a threshold–saturation approximation (Fig S2).

The relationship between species CUE and species abundance in Fig. S2 can be obtained as follows. Starting from the Microbial Consumer Resource Model (MiCRM), define:

$$\eta_{i\alpha} = 1 - \sum_{\beta=1}^{M} l_{\alpha\beta}^{i}, \quad g_i(R) = \sum_{\alpha=1}^{M} u_{i\alpha} \eta_{i\alpha} R_{\alpha}, \tag{A15}$$

and using the reference resource state $R^0$, define:

$$G_i^0 = \sum_{\alpha=1}^{M} u_{i\alpha} \eta_{i\alpha} R_{\alpha}^0, \quad U_i^0 = \sum_{\alpha=1}^{M} u_{i\alpha} R_{\alpha}^0. \tag{A16}$$

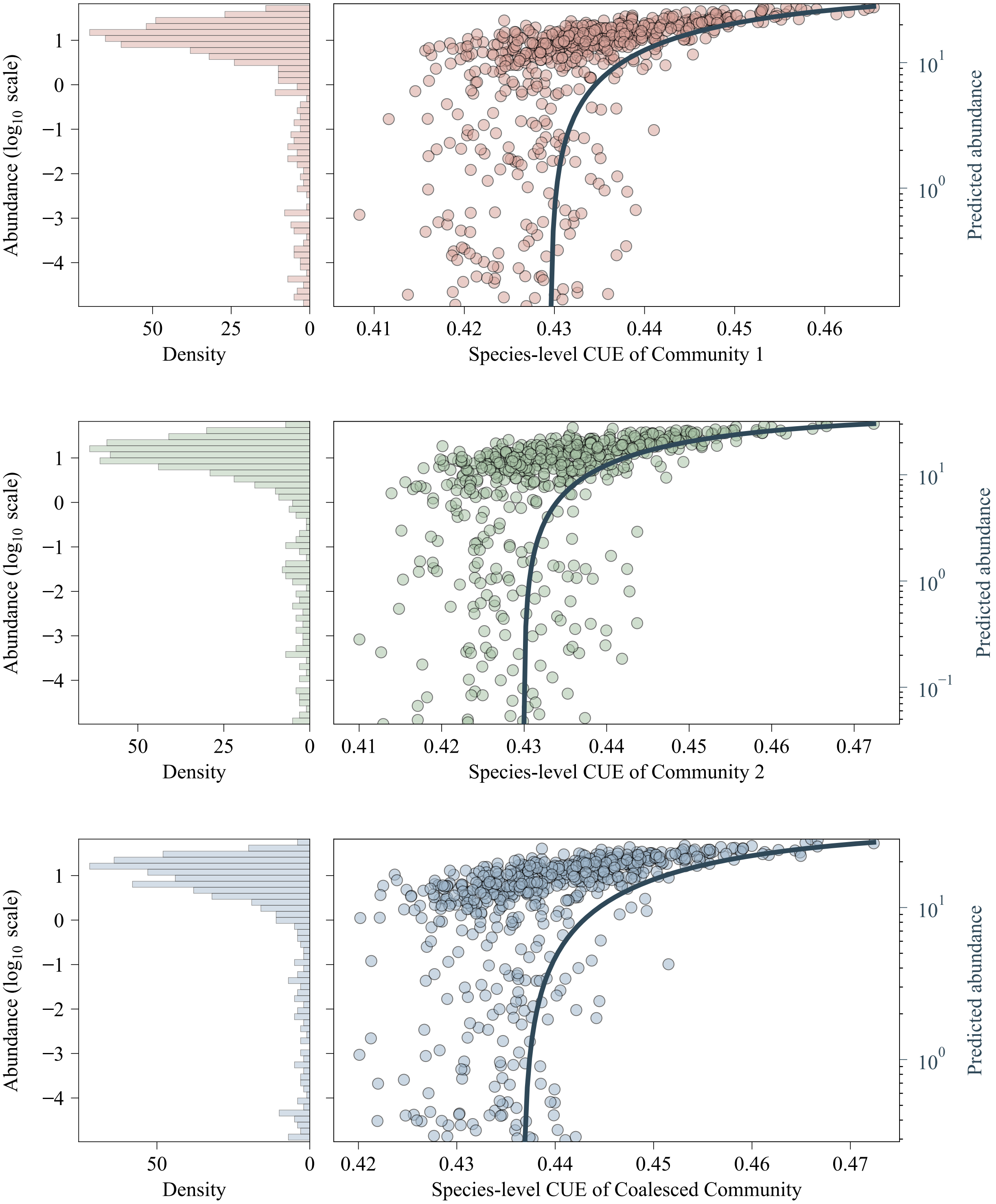


Figure S2: **Species-level CUE is associated with persistence and equilibrium biomass.** Left panels show the species abundance distributions of taxa retained after extinction filtering in each community. Right panels show equilibrium abundance as a function of species-level CUE. Solid lines show the theory-motivated threshold–saturation approximation (Eq. A24; Supplementary Section S3).

Then, the Carbon Use Efficiency (CUE) gives:

$$m_i = G_i^0 - \varepsilon_i U_i^0. \tag{A17}$$

If species $i$ survives at the equilibrium point, it satisfies:

$$g_i(R^*) = G_i^0 - \varepsilon_i U_i^0. \tag{A18}$$

In a resident environment $R^{\text{res}}$, the critical CUE is:

$$\varepsilon_{c,i} = \frac{G_i^0 - g_i(R^{\text{res}})}{U_i^0}. \tag{A19}$$

Therefore, species $i$ can only maintain a positive abundance when:

$$\varepsilon_i > \varepsilon_{c,i}. \tag{A20}$$

If we further introduce a resource depletion cost operator:

$$\mathcal{D}_i(C) = g_i(R^{\text{res}}) - g_i(R^*(C)), \tag{A21}$$

and assume its marginal form is:

$$\frac{d\mathcal{D}_i}{dC} = \frac{\chi_i}{1 - C/C_{\max,i}}, \tag{A22}$$

then we obtain:

$$C_i^* = C_{\max,i} \left[ 1 - \exp\left( -\frac{U_i^0}{\chi_i C_{\max,i}} (\varepsilon_i - \varepsilon_{c,i})_+ \right) \right]. \tag{A23}$$

Equivalently, written in a more compact form:

$$C_i^* = C_{\max,i} \left[ 1 - \exp\left( -\frac{(\varepsilon_i - \varepsilon_{c,i})_+}{H_i} \right) \right], \quad H_i = \frac{\chi_i C_{\max,i}}{U_i^0}. \tag{A24}$$

This relationship also satisfies:

$$C_i^* = \begin{cases} 0 & \text{if } \varepsilon_i \leq \varepsilon_{c,i}, \\ \frac{U_i^0}{\chi_i} (\varepsilon_i - \varepsilon_{c,i}) & \text{when } \varepsilon_i \gtrsim \varepsilon_{c,i}, \\ C_{\max,i} & \text{when } \varepsilon_i \gg \varepsilon_{c,i}. \end{cases} \tag{A25}$$

Figure S2 supports this approximation: across parental and daughter communities, equilibrium abundance increased with species CUE above an apparent persistence threshold, with progressively smaller gains at higher CUE. This pattern suggests that higher CUE can support persistence and greater biomass, while resource limitation constrains further abundance gains.

Parental communities may contribute unequal biomass during coalescence, potentially favouring the initially more abundant parent. To test whether CUE-associated persistence and dominance remain evident under an initial biomass disadvantage, we retained one parent at its equilibrium biomass and diluted the other to 10% or 1% of its equilibrium biomass before mixing. Initial resource abundances were set to $\mathbf{R}^0$, and the combined communities were simulated using the same procedure as in baseline coalescence. Each dilution treatment included ten replicates. These simulations tested how initial biomass disadvantages affected species persistence and coalescence outcomes.

Preferential persistence of higher-CUE species remained evident under initial biomass imbalance (Fig. S3). Across both the 10% and 1% parental dilution treatments, surviving taxa were concentrated toward the upper end of the species CUE distribution, whereas lower-CUE taxa were more frequently excluded.

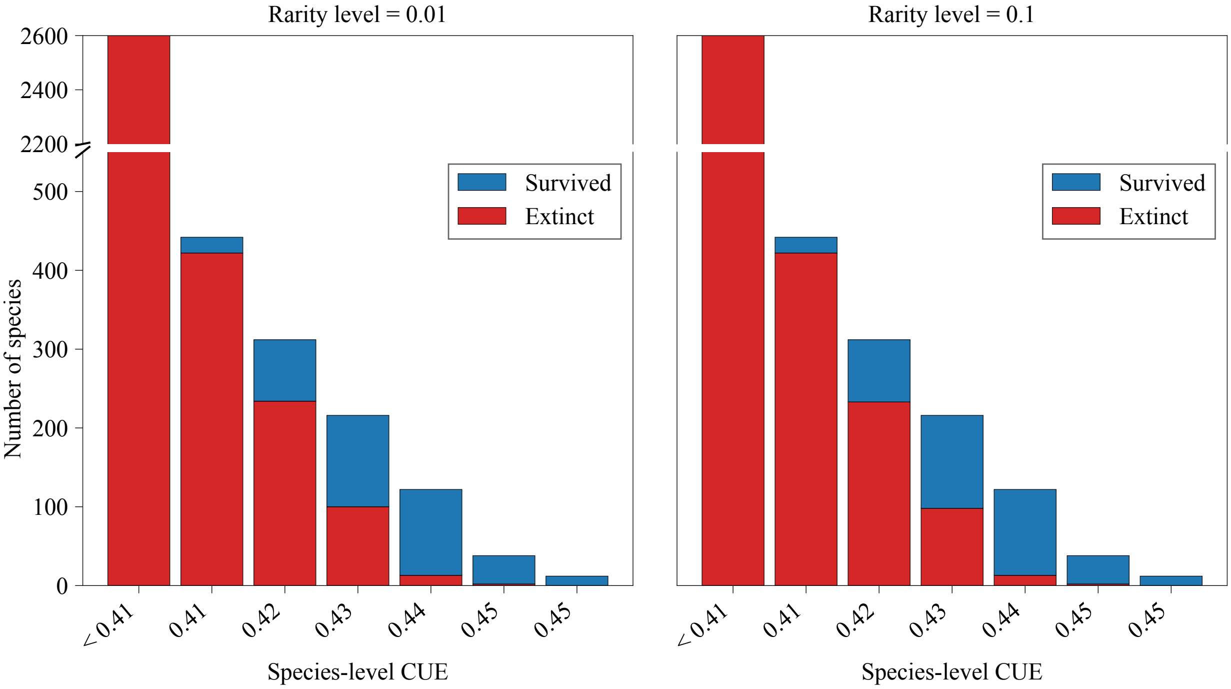


Figure S3: **CUE-based persistence filtering is robust to initial abundance.** Comparison of species-level CUE distributions for extinct (red) and surviving (blue) taxa across two rarity levels (0.01 and 0.1). Regardless of the initial rarity treatment, survival is consistently confined to the upper tail of the CUE distribution

### S5 The relationship between theoretical and empirical CUE

#### Linking the proxy to species theoretical CUE

In the MiCRM, species-level CUE is net biomass production per unit carbon uptake in a standardised resource environment $\mathbf{R}^0$:

$$\varepsilon_i = \frac{\sum_\alpha u_{i\alpha} \eta_{i\alpha} R^0_\alpha - m_i}{U^0_i}, \qquad U^0_i = \sum_\alpha u_{i\alpha} R^0_\alpha, \tag{A26}$$

where $\eta_{i\alpha} = 1 - \sum_\beta l^i_{\alpha\beta}$ is the retained fraction of consumed carbon and $m_i$ represents maintenance-associated respiratory loss.

Empirically, CUE is the fraction of consumed carbon allocated to biomass rather than lost through respiration, leakage, or maintenance. Operational estimates differ in what they capture: growth-yield assays ($\Delta C_i / \Delta S_i$), isotopic substrate partitioning ($^*C_{\text{biomass}} / (^*C_{\text{biomass}} + {}^*C_{\text{CO}_2})$), calorespirometry, and flux-balance analysis ($v_{\text{biomass}} / v_{\text{uptake}}$) all approximate the same allocation structure but depend on substrate identity, growth phase, and maintenance assumptions [Sinsabaugh et al., 2013, Geyer et al., 2016, 2019, Schimel et al., 2022, He et al., 2024].

To connect theory to an experimentally accessible quantity, we use a growth-respiration proxy from monoculture assays as an operational bridge. This indicator directly corresponds to the oxygen-dynamics method of Cakin et al. [2026], which simultaneously infers biomass production and respiration in monoculture—precisely the two fluxes that define a production-over-uptake CUE.

In the oxygen-dynamics framework, the specific growth rate is estimated from changes in cell density,

$$r_i = \frac{\ln N_{i,\text{final}} - \ln N_{i,\text{initial}}}{t_{\text{final}} - t_{\text{initial}}}, \tag{A27}$$

where $N_i$ is cell density. Since both production and respiration are expressed as biomass-specific rates, the biomass term cancels from the CUE ratio.

During early exponential growth in the standardised environment, $R_\alpha(t) \approx R_\alpha^0$, so the measured specific growth rate approximates the net per-capita rate,

$$r_i \approx g_i(R^0) = \sum_\alpha u_{i\alpha}\eta_{i\alpha}R_\alpha^0 - m_i, \tag{A28}$$

which combined with Eq. A26 gives

$$\varepsilon_i \approx \frac{r_i}{U_i^0}. \tag{A29}$$

The empirical proxy is a production-over-(production+respiration) flux ratio,

$$\widehat{\varepsilon}_i^{\text{resp}} = \frac{P_i}{P_i + R_i}, \tag{A30}$$

which, with biomass-specific rates, reduces to

$$\widehat{\varepsilon}_i^{\text{resp}} = \frac{r_i}{r_i + m_i}, \tag{A31}$$

with $m_i$ the carbon-equivalent biomass-specific respiratory/maintenance loss. The two coincide only when all non-growth loss is captured by respiration. Since the standardised uptake balance is $U_i^0 = r_i + m_i + L_i^0$ with leakage flux $L_i^0 = \sum_\alpha u_{i\alpha}R_\alpha^0(1 - \eta_{i\alpha})$, the theoretical CUE is

$$\varepsilon_i = \frac{r_i}{r_i + m_i + L_i^0} \quad \Longrightarrow \quad \widehat{\varepsilon}_i^{\text{resp}} \geq \varepsilon_i, \tag{A32}$$

with equality only when leakage is negligible or is absorbed into the measured loss term. Oxygen-dynamics measurements resolve growth and respiration well but do not directly measure resource-specific leakage $l_{\alpha\beta}^i$, hence the upward bias.

When $U_i^0$ and $m_i$ vary weakly across strains, substituting $r_i = \varepsilon_i U_i^0$ shows the mapping is positive and monotonic,

$$\widehat{\varepsilon}_i^{\text{resp}} = \frac{\varepsilon_i U_i^0}{\varepsilon_i U_i^0 + m_i}, \tag{A33}$$

$$\frac{\partial \widehat{\varepsilon}_i^{\text{resp}}}{\partial \varepsilon_i} = \frac{m_i U_i^0}{(\varepsilon_i U_i^0 + m_i)^2} > 0, \tag{A34}$$

but saturating: as $r_i$ grows large relative to $m_i$, the proxy approaches one and compresses variation among high-CUE strains. Accordingly, Fig. S4 should be read as demonstrating preserved *rank ordering* between theoretical and empirical-proxy CUE under controlled resource and maintenance conditions, not exact equality.

#### Growth rate-based proxy for community-level CUE

At the community level, the most common empirical definition is a production-over-(production+respiration) ratio,

$$\text{CUE}_{\text{comm}} = \frac{G_{\text{comm}}}{G_{\text{comm}} + R_{\text{comm}}}, \tag{A35}$$

where $G_{\text{comm}}$ and $R_{\text{comm}}$ are total community growth and respiration in carbon units [Sinsabaugh et al., 2013, Manzoni et al., 2012, Geyer et al., 2016]. Substrate-independent ($^{18}$O-water), labelled-substrate ($^{13}$C/$^{14}$C), and chemostat carbon-balance assays all estimate this ratio but differ in substrate specificity and in whether leaked carbon is counted as a loss or as recyclable community carbon [Spohn et al., 2016, Geyer et al., 2019, Schimel et al., 2022].

The oxygen-dynamics framework of Cakin et al. [2026] infers growth and respiration simultaneously from a single dissolved-oxygen time series. For a single population, it assumes exponential growth and biomass-proportional oxygen consumption,

$$\frac{dN_i}{dt} = r_i N_i, \tag{A36}$$

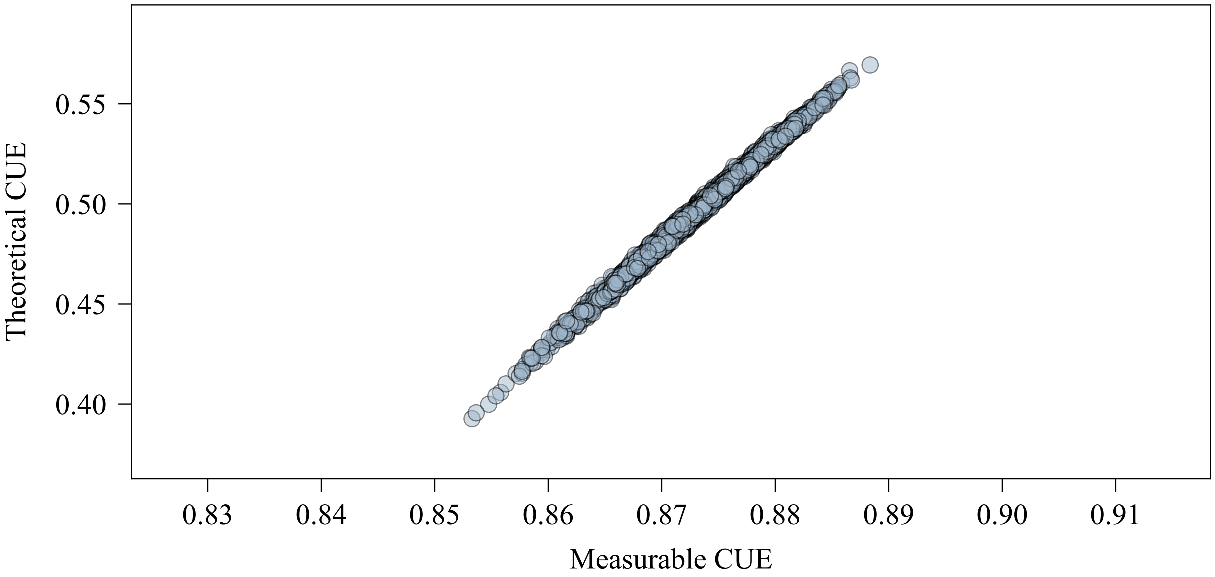


Figure S4: Relationship between theoretical species-level CUE, $\varepsilon_i$, and the respiration-based empirical proxy, $\widehat{\varepsilon}_i^{\text{resp}}$. Each point represents one species. Since $r_i = \varepsilon_i U_i^0$ under the standardised environment and $\widehat{\varepsilon}_i^{\text{resp}} = r_i/(r_i + m_i)$ is a saturating function of $r_i$, the relationship is positive and monotonic but compresses at high growth rates, preserving rank ordering.

$$\frac{dO_2}{dt} = -\rho_i N_i(t), \tag{A37}$$

where $N_i$ is cell density, $r_i$ the specific growth rate, and $\rho_i$ the per-cell oxygen consumption rate. Integrating gives the oxygen trajectory

$$O_2(t) = O_{2,0} - \frac{\rho_i N_{i,0}}{r_i} \left(e^{r_i t} - 1\right), \tag{A38}$$

whose fit recovers $r_i$ and $\rho_i$ from the same assay, reducing the temporal and volumetric mismatch of conventional CUE estimation.

Applied to the bulk oxygen trace of a mixed community, the same fit returns apparent community-level rates $r_{\text{comm}}$ and $\rho_{\text{comm}}$, and hence a community growth-respiration CUE,

$$\widehat{\varepsilon}_{\text{comm}}^{\text{resp}} = \frac{P_{\text{comm}}}{P_{\text{comm}} + R_{\text{comm}}} = \frac{r_{\text{comm}}}{r_{\text{comm}} + \rho_{\text{comm}}}, \tag{A39}$$

where $P_{\text{comm}}$ and $R_{\text{comm}}$ are total community production and respiration. Because every taxon enters this ratio through its actual contribution to growth and respiration, the measurement weights species by metabolic flux.

The theoretical quantity carrying the same weighting is the flux-weighted community CUE. Evaluating MiCRM fluxes under the standardised resource environment $R_\alpha^0$, let $U_i^0 = \sum_\alpha u_{i\alpha} R_\alpha^0$ be the potential uptake flux of species $i$, so that the standardised community production and uptake fluxes are

$$P_{\text{comm}}^0 = \sum_i C_i^* U_i^0 \varepsilon_i = \sum_i C_i^* \left[\sum_\alpha u_{i\alpha} R_\alpha^0 \eta_{i\alpha} - m_i\right], \tag{A40}$$

$$U_{\text{comm}}^0 = \sum_i C_i^* U_i^0. \tag{A41}$$

giving

$$\varepsilon_{\text{flux}} = \frac{P^0_{\text{comm}}}{U^0_{\text{comm}}} = \frac{\sum_i C_i^* \left[\sum_\alpha u_{i\alpha} R^0_\alpha \eta_{i\alpha} - m_i\right]}{\sum_i C_i^* \sum_\alpha u_{i\alpha} R^0_\alpha}. \tag{A42}$$

Here each species contributes in proportion to both its abundance $C_i^*$ and its uptake flux $U_i^0$, matching the implicit weighting of the oxygen-dynamics measurement.

Whether the empirical estimate equals $E_{\text{flux}}$ depends on where the consumed carbon goes. Splitting standardised uptake into production, respiration, and leakage gives the full balance

$U^0_{\text{comm}} = P^0_{\text{comm}} + R^0_{\text{comm}} + L^0_{\text{comm}}$, so that

$$\varepsilon_{\text{flux}} = \frac{P^0_{\text{comm}}}{P^0_{\text{comm}} + R^0_{\text{comm}} + L^0_{\text{comm}}}, \tag{A43}$$

$$\widehat{\varepsilon}^{\text{resp}}_{\text{comm}} = \frac{P^0_{\text{comm}}}{P^0_{\text{comm}} + R^0_{\text{comm}}}. \tag{A44}$$

The two coincide when leakage is negligible ($U^0_{\text{comm}} \approx P^0_{\text{comm}} + R^0_{\text{comm}}$); otherwise the respiration-based estimate exceeds $E_{\text{flux}}$ because unmeasured leaked carbon is omitted from its denominator.

### S6 Effects of coalescence on community feasibility and stability

To assess how coalescence influences community feasibility and stability, we compared the feasibility scale index (A49) and local asymptotic stability (A51) across parent communities and the resulting coalesced community.

The interaction coefficient between species $i$ and $j$, mediated by shared resources, is:

$$\alpha_{ij} = \sum_k \frac{u_{ik} \cdot u_{jk}}{R_k^*}, \tag{A45}$$

where $u_{ik}$ denotes the uptake preference of species $i$ for resource $k$, and $R_k^*$ is the equilibrium concentration of resource $k$. The interaction matrix $\mathbf{A} \in \mathbb{R}^{S \times S}$ is then defined as:

$$[\mathbf{A}]_{ij} = \alpha_{ij}. \tag{A46}$$

Feasibility is quantified using the feasibility scale index. For each community, $\mathbf{A}$ was first regularized as

$$\mathbf{A}_{\text{reg}} = \mathbf{A} + \delta_{\text{reg}} \mathbf{I}, \tag{A47}$$

where $\delta_{\text{reg}}$ is the smallest parameter such that $\text{cond}(\mathbf{A}_{\text{reg}}) \leq 10^{10}$. The log-volume of the feasibility domain was then computed from the singular values $\sigma_1, \ldots, \sigma_S$ of $\mathbf{A}_{\text{reg}}$:

$$\log V = -\frac{1}{2} \log \det\left(\mathbf{A}_{\text{reg}} \mathbf{A}_{\text{reg}}^\top\right) = -\sum_{i=1}^{S} \log \sigma_i \tag{A48}$$

the log-volume is normalized to a per-dimension scale:

$$\text{Feasibility Scale Index} = \frac{\log V}{S} \tag{A49}$$

This metric quantifies the size of the feasibility domain as the reciprocal of the geometric mean of the singular values of $\mathbf{A}_{\text{reg}}$. Geometrically, it represents the average extent of the feasibility domain along each species dimension: larger values indicate that a community tolerates wider parameter fluctuations while maintaining feasibility, reflecting greater structural robustness.

Community stability was assessed via the leading eigenvalue of the community Jacobian matrix evaluated at the feasible equilibrium $\mathbf{C}^*$:

$$\mathbf{J} = \text{diag}(\mathbf{C}^*) \cdot \mathbf{A} \tag{A50}$$

$$\lambda_{\max} = \max_i \ \text{Re}(\lambda_i(\mathbf{J})) \tag{A51}$$

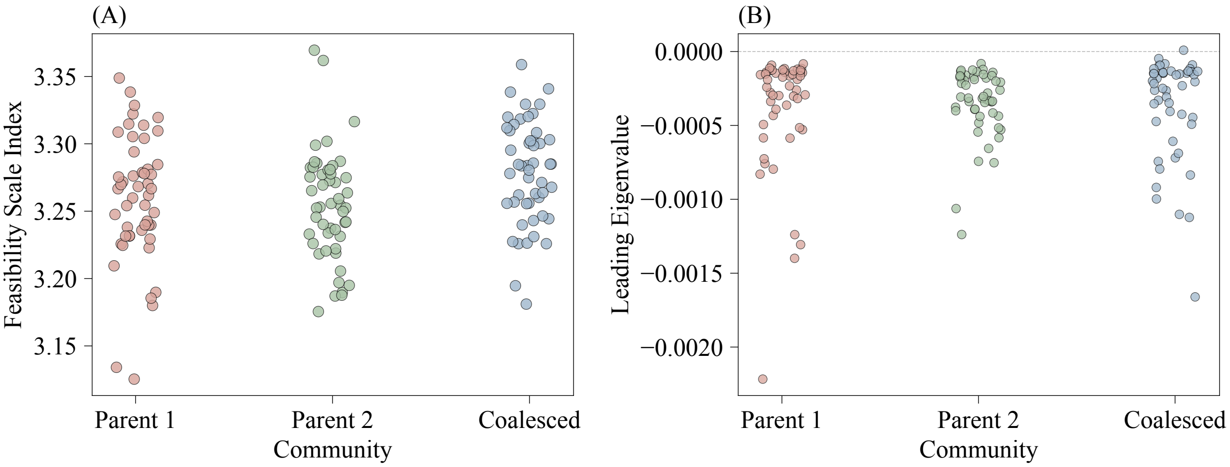


Figure S5: Comparison of feasibility and stability across parent and coalesced communities. **(A) Feasibility domain size is preserved after coalescence.** Higher values indicate a larger average width of the feasibility domain per species dimension. Feasibility remained comparable before and after coalescence. **(B) Community stability remained comparable before and after coalescence.** More negative values indicate faster asymptotic decay of small perturbations; the dashed line marks zero.

The community is locally stable if and only if $\lambda_{\max} < 0$.

Both feasibility and scale index and stability is mainly conserved after coalescence (Figure S5).
